# Synergistic Bioelectrochemical Coupling of ANAMMOX and Acetogenic Carbon Fixation for Simultaneous Bioremediation of Nitrogen and Carbon Pollution

**DOI:** 10.64898/2026.12.04.771364

**Authors:** A. Abbas, M. Ahsanul Islam

## Abstract

The discharge of fixed nitrogen compounds (NH_4_^+^, NO_3_^-^, NO_2_^-^) from wastewater and the continued accumulation of atmospheric CO_2_ are among the most pressing environmental challenges worldwide. However, existing treatment technologies typically address these issues separately, highlighting the need for integrated systems capable of coupling fixed nitrogen removal with biological CO_2_ conversion. This study demonstrates a novel integrated bioelectrochemical system (BES) that simultaneously couples anaerobic ammonium oxidation (ANAMMOX) at the anode with acetogenic CO_2_ fixation at the cathode, enabling concurrent nitrogen removal and carbon valorisation in a one-pot configuration. Performance of the BES with ANAMMOX bacteria (BES_ANA) was evaluated under three applied anodic potentials (+400, +600, and +800 mV vs. Ag/AgCl), while the coupled ANAMMOX–acetogen BES system (BES_CAN) was tested under both ANAMMOX-driven (+800 mV vs. Ag/AgCl) and acetogen-driven (−800 mV vs. Ag/AgCl) configurations. Ammonium removal rates increased progressively with applied potentials, from 40.24 ± 1.04 mg.L^-1^.d^-1^ at +400 mV to 51.27 ± 1.03 mg.L^-1^.d^-1^ at +800 mV, corresponding to removal efficiencies of 74.31% to 93.70%, respectively. Scanning electron microscopy (SEM) confirmed that the applied potential promoted the formation of a denser, more compact ANAMMOX biofilm on the anode surface, consistent with their enhanced metabolic activities. These results demonstrate that bioelectrochemical coupling of ANAMMOX and acetogens provides a synergistic, energy-efficient platform for simultaneous wastewater nitrogen removal and CO_2_ conversion into value-added chemicals, offering a promising strategy for integrated environmental bioremediation and resource recovery.

**Highlights:**

- Novel ANAMMOX-acetogen bioelectrochemical coupling demonstrated
- Simultaneous nitrogen removal and carbon valorisation achieved in a single BES
- ANAMMOX-driven BES operation achieved 95.6% ammonium removal efficiency
- Acetogen-driven BES operation produced >300 mg L⁻¹ acetate from CO_2_
- Applied potentials enhanced biofilm formation and electron transfer

## Introduction

Excessive nutrient discharge in the form of fixed nitrogen compounds (e.g., NH_4_^+^, NO_3_^-^, NO_2_^-^) into water bodies (Wurtsbaugh et al., 2019) and the continuous rise of atmospheric CO_2_ (Zhang et al., 2024) have become two of the most critical environmental challenges of the 21^st^ century. Nitrogen-rich effluents from agricultural runoff, industrial processes, and municipal wastewater contribute to eutrophication and harmful algal blooms, severely disrupting aquatic ecosystems. Simultaneously, escalating CO_2_ emissions drive global warming and climate instability, demanding urgent development of carbon capture and utilisation strategies. Addressing these two pollution streams independently is inherently inefficient; thus, an integrated treatment approach that simultaneously manages both nitrogen and carbon cycles would represent a significant advance in sustainable environmental engineering (El Abbadi et al., 2025;He et al., 2023). Ammonium (NH_4_^+^), one of the most prevalent nitrogen contaminants in wastewater, is conventionally treated through nitrification-denitrification processes. However, these methods are energy-intensive, generate substantial sludge, and rely heavily on external organic carbon sources, limiting their long-term sustainability (Zhang et al., 2008; Hu et al., 2013).

The anaerobic ammonium oxidation (ANAMMOX) process has emerged as a more energy-efficient and environmentally sustainable alternative (Kuenen, 2008), wherein strictly anaerobic specialised bacteria convert NH_4_^+^ directly into dinitrogen gas (N_2_) under anaerobic conditions, using nitrite (NO_2_^⁻^) as the electron acceptor (Mulder et al., 1995; Ponce-Jahen et al., 2023). This process requires inorganic carbon input and produces minimal sludge (Van De Graaf et al., 1995; Ali and Okabe, 2015). However, the exceptionally slow growth rates of ANAMMOX bacteria, with doubling times ranging from 1.8 to 14 days, remain a major obstacle to their widespread industrial application (Ali and Okabe, 2015).

Bielski and Islam developed a pangenome-scale constraint-based metabolic model (iRB399) for ANAMMOX (Bielski and Islam, 2024), which identified that the primary metabolic bottleneck in ANAMMOX bacteria lies in their energy metabolism, specifically in the low thermodynamic efficiency of the electron transport chain (ETC), estimated at only 16.7%, which severely limits ATP production and consequently growth rate. Notably, model simulations demonstrated that improving ETC efficiency yields a significantly greater increase in growth rate compared to simply increasing substrate availability, highlighting that augmenting energy supply to ANAMMOX bacteria is a more effective strategy for enhancing the growth rate and optimising their nitrogen removal performance (Fu et al., 2023; Wang et al., 2024a).

Bioelectrochemical systems (BESs) have emerged as an innovative platform to overcome these limitations by integrating microbial metabolism with external electrical energy (S. Wang et al., 2024). In BES configurations, microorganisms interact directly with electrodes to catalyse oxidation and reduction reactions, enabling precise control of electron flow and enhancement of microbial activity (Khanthong et al., 2023). Incorporating ANAMMOX bacteria at the anode of a BES allows metal electrodes to serve as alternative electron acceptors in the absence of NO_2_^⁻^, while the applied potential stimulates extracellular electron transfer (EET) to promote biofilm formation and enhance the overall nitrogen removal performance (Rodríguez Arredondo et al., 2015).

Beyond nitrogen removal, BESs can simultaneously address CO_2_ emissions through cathodic reduction of CO_2_ into organic acids. Acetogenic microorganisms at the cathode can utilise electrons derived from the anodic reaction by ANAMMOX bacteria to reduce CO_2_ into value-added commodity chemicals such as acetate, propionate, and butyrate via the Wood-Ljungdahl (WL) pathway (Priks et al., 2024). This dual-function configuration offers compelling environmental and economic advantages: simultaneous nitrogen elimination from wastewater and CO_2_ valorisation into useful chemical products (Badgujar et al., 2020).

Although ANAMMOX-based BESs have been explored for enhanced nitrogen removal purposes (Khanthong et al., 2023; Rodríguez Arredondo et al., 2015), and acetogenic CO_2_ reduction has been demonstrated independently in microbial electrosynthesis (MES) systems (Priks et al., 2024; Badgujar et al., 2020), the integration of both processes within a single bioelectrochemical reactor has received very limited attention. To date, no study has systematically evaluated the synergistic coupling of electroactive ANAMMOX at the anode with acetogenic carbon fixation at the cathode under varied electrochemical configurations, nor assessed the trade-offs between nitrogen removal efficiency and organic acid production within such a system. To address this gap, we first evaluated the performance of a BES integrated with ANAMMOX bacteria (BES_ANA) for ammonium removal purposes.

Building on these findings, we then developed a novel integrated BES reactor termed BES_CAN, which couples ANAMMOX-mediated ammonium oxidation at the anode with acetogen-based non-photosynthetic CO_2_-fixation at the cathode, enabling simultaneous bioremediation of nitrogen and carbon pollution in a one-pot setup. In this configuration, electroactive ANAMMOX bacteria oxidise NH_4_^+^ to N_2_ gas while transferring electrons to the anode, which are then subsequently utilised by acetogenic microorganisms at the cathode to reduce CO_2_ into organic acids under strictly anaerobic conditions. Specifically, this study aims to: (i) evaluate the effect of Fe^2+^ enrichment in the medium and applied anodic potential (+400, +600, and +800 mV vs. Ag/AgCl) on ANAMMOX activity and ammonium removal efficiency in the BES_ANA reactor; (ii) assess the performance of the coupled BES_CAN reactor under two electrochemical configurations, namely ANAMMOX-driven (+800 mV) and acetogen-driven (-800 mV) configurations, in terms of nitrogen removal efficiency, coulombic efficiency, and organic acid production performances; and (iii) characterise the influence of applied potential on the biofilm morphology and elucidate the electrochemical interactions between ANAMMOX and acetogenic consortia. By addressing these objectives, this study contributes to the development of integrated, energy-efficient bioelectrochemical platforms for sustainable wastewater treatment and resource recovery applications.

## Materials and Methods

### Chemicals and media preparation

All chemicals were purchased from Fisher Scientific (Loughborough, UK) unless otherwise specified. The base medium for culturing ANAMMOX bacteria was prepared following a previously reported procedure (Wang et al., 2025), and contained (per litre): 105 mg NaNO_2_, 250 mg (NH_4_)_2_SO_4_, 500 mg KHCO_3_, 27 mg KH_2_PO_4_, 300 mg MgSO_4_·7H_2_O, 180 mg CaCl_2_·2H_2_O, 1 mL trace element solution S1, and 1 mL trace element solution S2. Trace element solution S1 consisted of (g L^-1^): 5.0 Ethylenediaminetetraacetic acid (EDTA) and 5.0 FeSO_4_·7H_2_O. Trace element solution S2 consisted of (g L^-1^): 15.0 EDTA, 0.43 ZnSO_4_·7H_2_O, 0.24 CoCl_2_·6H_2_O, 0.99 MnCl_2_·4H_2_O, 0.25 CuSO_4_·5H_2_O, 0.22 Na_2_MoO_4_·2H_2_O, 0.19 NiCl_2_·6H_2_O, 0.21 Na_2_SeO_4_·10H_2_O, and 0.014 H_3_BO_3_. To promote ANAMMOX activity, Fe^2+^ (100 mg L^-1^) was supplemented, and the concentrations of NaNO_2_ and (NH_4_)_2_SO_4_ were increased to 450 mg L^-1^ and 1.09 g L^-1^, respectively. For the bioelectrochemical experiments, NaNO_2_ was omitted while (NH_4_)_2_SO_4_ was increased to 2.93 g L^-1^ to allow active ANAMMOX bacteria to serve as anodic electron donors. All media were adjusted to pH 7.5 ± 0.1 before sterilisation.

The base medium for the acetogenic mixed culture was prepared following our previous study (Abbas and Islam, 2026), and contained (per litre): 0.25 g KH_2_PO_4_, 0.35 g K_2_HPO_4_, 0.50 g KCl, 0.25 g NH_4_Cl, 0.60 g MgCl_2_·6H_2_O, 0.15 g CaCl_2_·2H_2_O, 1.20 g NaCl, 1 mL trace metal solution, 0.01 g yeast extract, 0.1 mL tungstate–selenium solution, and 2.5 mL vitamin solution. The medium was further supplemented with nutrient broth and sodium 2-bromoethanesulfonate (5 mM) to provide an organic carbon source and inhibit methanogenic activity, respectively. During enrichment, cultures were incubated anaerobically under CO_2_-rich conditions to favour acetogenic metabolism; for the bioelectrochemical experiments, nutrient broth was omitted to promote autotrophic CO_2_ reduction at the cathode.

### Development, enrichment, and optimisation of ANAMMOX and acetogenic cultures

The seed sludge for the ANAMMOX culture was obtained from the DEMON tank of a wastewater treatment plant (Basingstoke, UK), following a previously reported procedure (Wang et al., 2025). ANAMMOX bacterial cultures were developed and enriched by adapting procedures described in (Isaka et al., 2006). The activation and maintenance of ANAMMOX cultures were carried out through three sequential phases: (1) a start-up phase using the base medium; (2) an enrichment phase, in which the base medium was supplemented with 100 mg L⁻¹ Fe²⁺; and (3) an optimisation phase, conducted in a BES reactor to enhance the ammonium-removal capability of ANAMMOX bacteria. NH_4_^+^ concentrations were further increased to various levels to evaluate ANAMMOX growth under different medium compositions and environmental setups.

The acetogenic inoculum was an enriched mixed culture originating from the activated sludge of the Severn Trent wastewater treatment plant (Leicestershire, UK), and the enrichment and maintenance of the acetogenic culture followed the procedures described in our previous study (Abbas and Islam, 2026).

### BES reactor construction and operation

BES reactor components were obtained from Fuel Cell Store (Texas, USA). Reactors were constructed from Perspex with external dimensions of 8.5 × 9.0 × 7 cm (W × H × D). The anodic and cathodic chambers (5.5 × 5.5 × 3.0 cm each) were separated by a cation exchange membrane (Fumasep FKB CEM PEEK exchange membrane; thickness 110–140 μm (dry); weight per unit area 10–13 mg cm^-2^; ion exchange capacity 0.8–1.0 meq g^-1^). Membranes were pretreated in 0.5 M NaCl at 25 °C for 24 h. A polytetrafluoroethylene (PTFE)-treated (10%) carbon cloth gas diffusion layer (4 × 5 cm^2^; thickness 0.41 mm; 200 g m^-2^) was used as the cathode, fitted with an Ag/AgCl reference electrode, while a titanium mesh (3 × 4 cm^2^) was used as the anode. Each chamber was operated with a working liquid volume of 100 mL, occupying the full internal volume of the chamber with no dedicated headspace; evolved gases were continuously vented through an outlet and were not collected or quantified in this study. Electrodes were connected using titanium wires. The Ag/AgCl reference electrode was calibrated at +0.209 V versus the standard hydrogen electrode (SHE); unless otherwise specified, all applied potentials in this study are reported against the Ag/AgCl reference electrode (Nastro et al., 2023).

Salt bridges were prepared using 2.0 g agar and 8.7 g NaCl dissolved in 50 mL deionised water. The molten gel (3 mL) was transferred into pipette tips, solidified, and sealed after inserting the reference electrode. Electrochemical measurements were conducted using a four-channel potentiostat (Whistonbrook, UK) in a three-electrode configuration. Chronoamperometry was applied to maintain constant potentials, and current was continuously recorded.

During BES_ANA operation, the anode chamber was supplied with the modified ANAMMOX medium (NaNO_2_ omitted, NH_4_^+^ concentration elevated), while the cathode chamber was filled with distilled water. Both media were purged with high-purity N_2_ for 30 min before use to ensure anaerobic conditions exist. An external potential of +400, +600, or +800 mV vs. Ag/AgCl was applied to the anode to investigate the effect of electrical stimulation on ammonium oxidation, with control experiments conducted under open-circuit (0 mV) conditions to evaluate baseline microbial activity. For the combined ANAMMOX–acetogen bioelectrochemical experiments, using the BES_CAN reactor, the anode chamber was supplied with the same modified ANAMMOX medium as in BES_ANA, while the cathode chamber was filled with the acetogenic growth medium. Two operational configurations were tested to evaluate electron transfer between the microbial communities: (i) an ANAMMOX-driven configuration, in which the anode (ANAMMOX side) was set as the working electrode and polarised at +800 mV vs. Ag/AgCl, while the cathode served as the counter electrode to enhance anodic ammonium oxidation and assess the resulting electron flow toward the acetogenic biofilm; and (ii) an acetogen-driven configuration, in which the cathode (acetogen side) was designated as the working electrode and polarised at −800 mV vs. Ag/AgCl, while the anode functioned as the counter electrode to stimulate cathodic CO_2_ reduction to organic products driven by electrons derived from the anodic process. Each applied-potential condition for both BES_ANA and BES_CAN systems was operated using two independent reactors (biological replicates, n = 2) running in parallel under identical conditions. All experiments were performed at ambient temperature (18–25°C) unless otherwise stated.

### Sampling and analyses

Influent and effluent samples were collected every 7 days during the initial ANAMMOX growth and enrichment phases, and daily during performing the bioelectrochemical experiments. Samples were centrifuged at 4700 rpm for 30 min, and the supernatant was filtered through 0.45 μm syringe filters (Millex, USA) before analysis. Concentrations of NH_4_^+^ and NO_2_^-^ were quantified using Spectroquant test kits (Supelco, Merck, Gillingham, Dorset, UK) according to the manufacturer’s instructions, with absorbance measured by UV-Vis spectrophotometry (Model 6715 UV/Vis, Jenway). pH was measured daily using a pH meter (HI-1093B, Hanna Instruments). The complete pH dataset for all reactor conditions is provided in Tables S1–S3 in the Supplementary Material.

Volatile fatty acids (VFAs), including acetate, propionate, butyrate, and hexanoate, were quantified by ion chromatography (Eco IC, Metrohm, Switzerland), equipped with a Metrohm 6.1005.200 column and an autosampler. Before analysis, samples were filtered through 0.22 µm syringe filters to remove particulates, diluted 1:1 with deionised water, and acidified with 20 µL of concentrated hydrochloric acid (HCl) to achieve pH < 2. Quantification was performed using a seven-point external calibration curve prepared from commercially available VFA standards (Sigma-Aldrich, UK) at concentrations ranging from 1 to 500 mg L^-1^.

### Scanning electron microscopy (SEM)

Biofilm morphology on electrodes and suspended sludge samples was examined by scanning electron microscopy (SEM) using a JEOL JSM-7100F field emission gun scanning electron microscope (Loughborough Materials Characterisation Centre, Loughborough University, UK) fitted with a Lower Electron Detector (LED), operated at an accelerating voltage of 5.0 kV and a working distance of 9.1–9.6 mm. Prior to imaging, samples were sputter-coated with a thin gold/palladium (Au/Pd) layer to enhance surface conductivity. Sample preparation otherwise followed a previously described protocol (Oshiki et al., 2013).

### Calculations

The ammonium removal rate (RR in mg.L^-1^.day^-1^) was calculated using the following equation and adopted from a previously reported method (Wang et al., 2023):

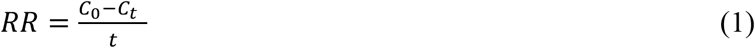

where C_0_ and C_t_ are initial and final ammonium concentrations, respectively and t is time in days. The ammonium removal efficiency (RE) was calculated using the following equation:

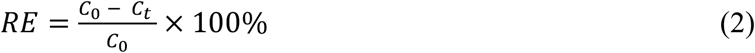

The coulombic efficiency (CE) was calculated adopted from a previously reported method (T. Wang et al., 2024), as:

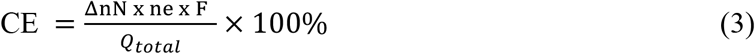

where ΔnN is the number of moles of N removed, ne is the number of electrons transferred per mole of N, F is the Faraday constant, and Q_total_ is the total measured charge passed (Coulombs). Samples from each of the two biological replicate reactors were analysed in technical duplicates, and reactor-level means were used to calculate the overall mean ± standard deviation across the two biological replicates (n = 2) for each condition. Statistical significance between conditions was evaluated using an unpaired two-tailed Student’s t-test (α = 0.05).

The CO_2_ reduction rate (mg L^-1^ d^-1^) was estimated from the carbon content of the VFAs (acetate, propionate, butyrate, and hexanoate) produced at the cathode, assuming that all organic carbon in these products originated from cathodic CO_2_ reduction via the WL pathway, following a carbon mass-balance approach adapted from (Pepè Sciarria et al., 2018). For each VFA, the equivalent mass of CO_2_ fixed was calculated as:

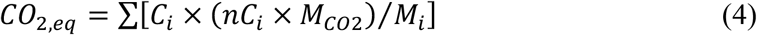

where *C_i_* is the measured concentration of VFA_i_ (mg L^-1^), *nC_i_* is the number of carbon atoms in VFA_i_, *M_CO2_* is the molar mass of CO_2_ (44 g mol^-1^), and *M_i_* is the molar mass of VFA_i_.

The CO_2_ reduction rate was then calculated as the change in total *CO_2,eq_* over the corresponding time interval:

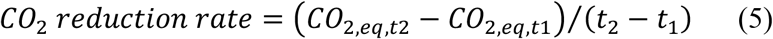

## Results and Discussion

### Ammonium removal performance from the first growth and after enrichment

During the activation and enrichment processes, water samples were periodically collected from the enrichment bottles and analysed to assess the bacterial-mediated anaerobic oxidation of NH_4_^+^. Over the 18-week operation, the ANAMMOX process was categorised into three phases based on the medium type used and the NH_4_^+^ removal efficiency, providing a detailed overview of ANAMMOX cultures long-term NH_4_^+^ removal performance and the progressive enhancement of ANAMMOX activity achieved through culture enrichment and optimisation processes. In Phase I that lasted for 8 weeks, the ANAMMOX culture sourced from the seed sludge was cultivated in a synthetic mineral medium containing KHCO_3_ as the inorganic carbon source. NH_4_^+^ removal commenced within the first week of inoculation; however, both the growth rate and NH_4_^+^ removal rate remained considerably low, consistent with the characteristically slow growth kinetics of ANAMMOX bacteria previously reported in the literature. The NH_4_^+^ removal rate, NO_2_^-^ removal rate, and growth rate of the ANAMMOX cultures in this phase were 14.07 mg·L^-1^·week^-1^, 14.25 mg·L^-1^·week^-1^, and 0.027 day^-1^, respectively. In Phase II (which also lasted for 8 weeks), ANAMMOX bacteria were enriched by supplementing the growth medium with 100 mg·L^-1^ Fe^2+^, and ANAMMOX growth was evaluated through monitoring NH_4_^+^ and NO_2_^-^ removal rates. In this phase, NH_4_^+^ was consumed alongside NO_2_^-^ at a molar ratio of 1:1.03 (NH_4_^+^: NO_2_^-^ /Table S4 in the Supplementary Material). This ratio is somewhat lower than the value of 1:1.32 reported by Zhang et al., (2008) and Isaka et al., (2006), possibly reflecting differences in enrichment stages, biomass-to-substrate ratio, or partial utilisation of NO_2_^-^ for biomass synthesis rather than being exclusively used as the terminal electron acceptor. Nonetheless, both values fall within the broader range reported for ANAMMOX stoichiometry in mixed-culture systems, supporting the identification of ANAMMOX as the dominant nitrogen-transformation process in this phase. Following Fe^2+^ supplementation, the exponential growth phase commenced after day 8 (Figure 1). Despite the lower temperature (18–25°C) employed in the present study, the observed exponential growth of the enriched ANAMMOX culture was notably faster than the 10–22 days reported by Cho et al., (2020) at a cultivation temperature of 35°C. This outcome suggests that Fe^2+^ supplementation may compensate for the reduced metabolic rates typically associated with lower cultivation temperatures, potentially through enhanced electron transfer in ANAMMOX bacteria.

**Figure 1.**
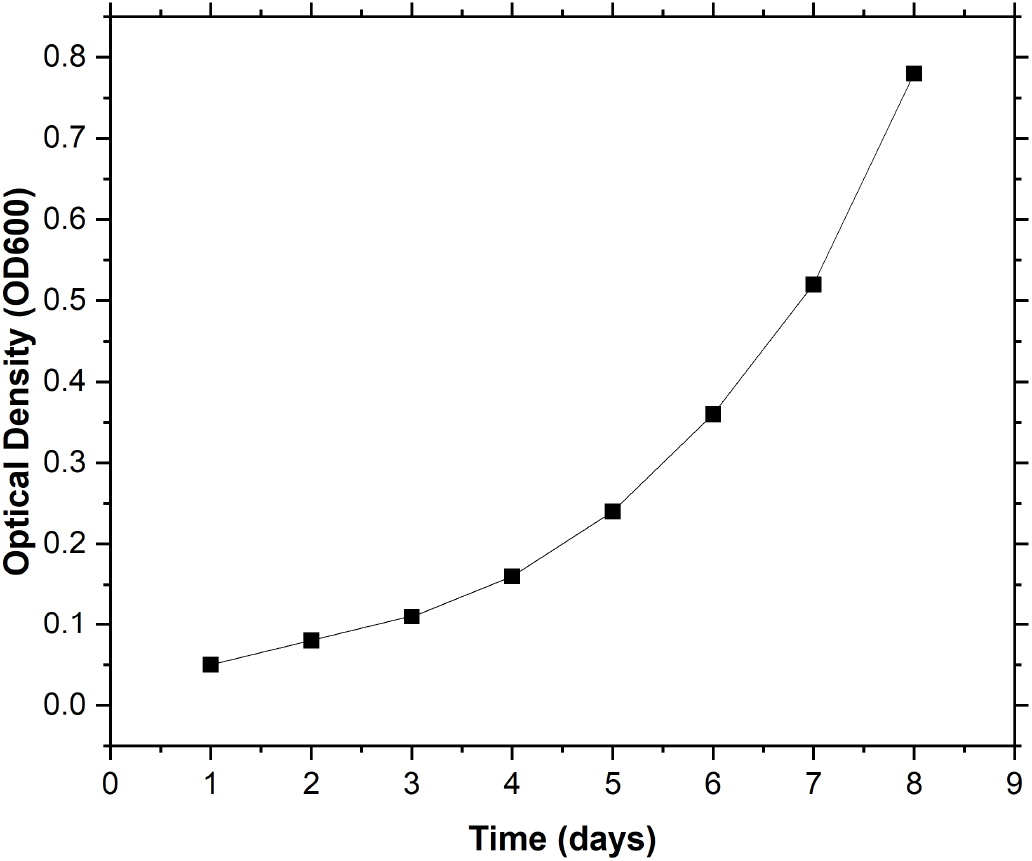
ANAMMOX growth profile using the Fe^2+^-supplemented growth medium. The measured optical density (OD600) at 600 nm wavelength of ANAMMOX culture is showing the enhanced ANAMMOX growth profile under Fe^2+^ supplemented growth medium.

Two mechanisms have been proposed for microbial Fe^2+^ oxidation in ANAMMOX bacteria: cell surface oxidation and intracellular oxidation (Oshiki et al., 2013; Liu et al., 2024). In the cell surface mechanism, electrons from Fe^2+^ oxidation are transferred into the cells and ultimately passed to nitrate reductase, which reduces NO_2_^-^. In the intracellular mechanism, membrane proteins facilitate the uptake of Fe^2+^ and the subsequent export of Fe^3+^ following intracellular oxidation (Oshiki et al., 2013). Given that ANAMMOX bacteria contain three distinct compartments, namely paryphoplasm, riboplasm, and anammoxosome (van Niftrik and Jetten, 2012), Fe^2+^ or its derived electrons must traverse these compartments to participate in metabolic reactions. The precise biochemical mechanisms underlying nitrite-dependent Fe^2+^ oxidation in ANAMMOX bacteria remain inadequately characterised and warrant further investigation. Notably, Fe^2+^ supplementation significantly enhanced the nitrogen removal performance of the ANAMMOX culture. Following enrichment, the ANAMMOX growth rate increased from 0.027 day^-1^ to 0.040 day^-1^, while NH_4_^+^ and NO_2_^-^ removal rates reached 33.06 mg·L^-1^.day⁻¹ and 32.95 mg·L⁻¹·day^-1^, respectively. The enhanced Fe^2+^ likely facilitated the formation of extracellular polymeric substances (EPS) or enhanced microbial electron transfer, thereby strengthening ANAMMOX metabolic activity and supporting biomass growth (Liu and Ni, 2015).

### Effect of electricity as an external energy source for the BES_ANA reactor

In Phase III (which lasted for 2 weeks), an external electric potential was applied to the anode to further enhance ANAMMOX performance, replacing nitrite as the terminal electron acceptor. Three applied potentials (+400, +600, and +800 mV vs. Ag/AgCl) were evaluated alongside an open-circuit control (0 mV) to establish baseline microbial activity in the absence of electrical stimulation. Under open-circuit conditions, ammonium removal remained minimal, confirming that electrochemical stimulation was the primary driver of enhanced nitrogen removal in the BES reactors.

Ammonium removal rates increased progressively with applied potential, from 40.24 ± 1.04 mg·L^-1^·d^-1^ at +400 mV to 43.31 ± 1.05 mg·L^-1^·d^-1^ at +600 mV and reaching 51.27 ± 1.03 mg·L^-1^·d^-1^ at +800 mV, corresponding to removal efficiencies of 74.31%, 79.37%, and 93.70%, respectively (Table 1). These differences in ammonium removal rates observed among the three applied potentials were statistically significant (t-test, p < 0.05; Tables S5–S7, Supplementary Material) and were sustained throughout the 14-day experimental period (Figure 2a). The highest coulombic efficiency (56.5%) was likewise observed at +800 mV (Figure 2b), a range comparable to the enhanced ANAMMOX activity reported by Yin et al., (2015) across a similar potential range (0.01–0.32 V).

**Figure 2.**
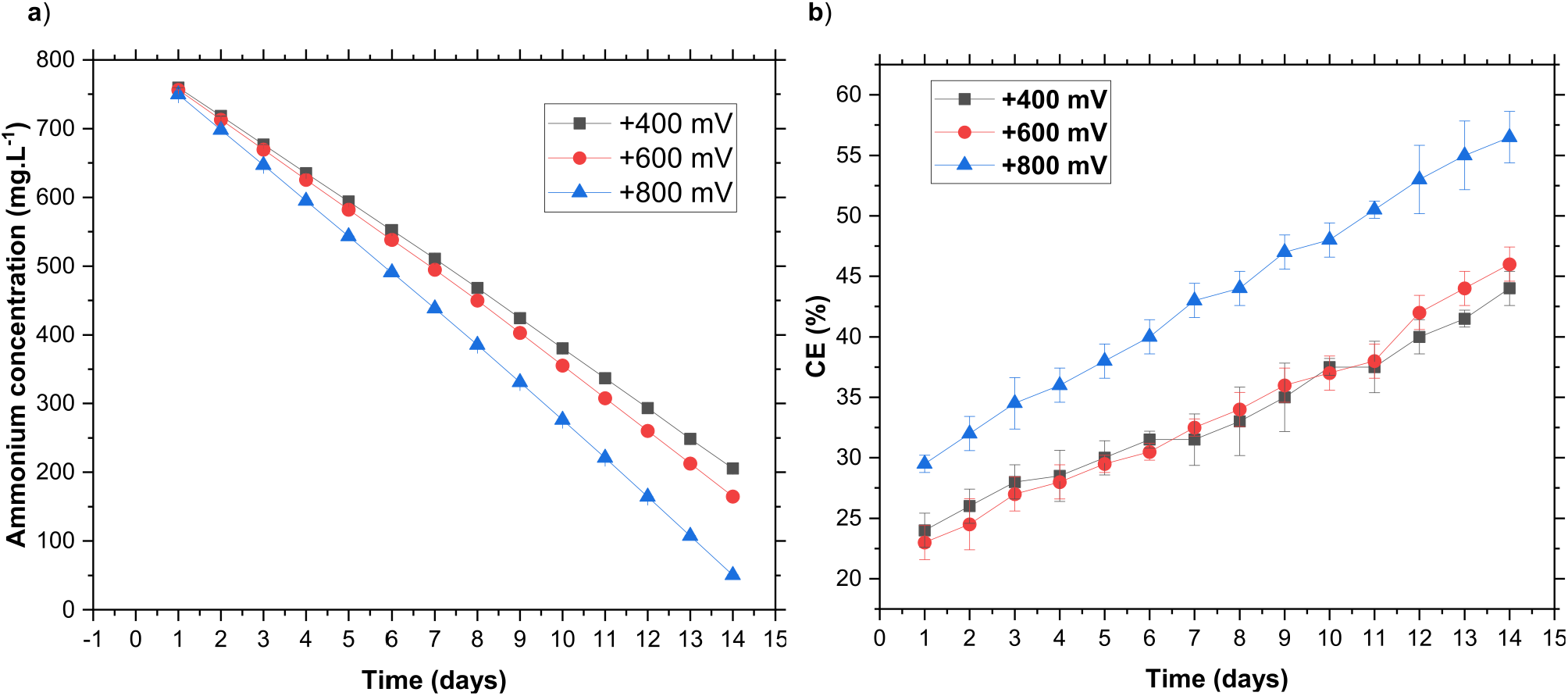
Ammonium concentration and coulombic efficiency (CE) of BES_ANA reactors. (a) Ammonium concentration (mg·L⁻¹) over time (days) in BES_ANA reactors operated at different applied electric potentials (+400 mV, +600 mV, and +800 mV vs Ag/AgCl). Higher potential corresponds to faster ammonium removal rates, with the +800 mV condition showing the most rapid decrease in ammonium concentration over the 14 days (left). (b) Coulombic efficiency of BES_ANA reactors operated at applied potentials of +400 mV, +600 mV, and +800 mV vs Ag/AgCl over the 14 days (right).

**Table 1.** Comparison of ammonium removal rates, removal efficiency, and coulombic efficiency in BES_ANA reactors operated under different applied potentials (+400, +600, and +800 mV vs Ag/AgCl).

| Applied Potential (mV vs Ag/AgCl) | Initial NH<sub>4</sub><sup>+</sup> concentration (Co, mg.L<sup>-1</sup>) | Final NH<sub>4</sub><sup>+</sup> concentration (Ct, mg.L<sup>-1</sup>) | Removal Efficiency (%) | Removal Rate (mg.L<sup>-1</sup>.d<sup>-1</sup>) | Maximum Coulombic Efficiency (%) |
|---|---|---|---|---|---|
| +400 | 800 | 205.47 | 74.31 | 40.24 | 44.0 |
| +600 | 800 | 164.99 | 79.37 | 43.31 | 46.0 |
| +800 | 800 | 50.40 | 93.70 | 51.27 | 56.5 |

This clear, dose-dependent relationship between applied potential and ammonium removal indicates that removal was driven by microbial electroactivity rather than passive chemical effects. Using electrodes as terminal electron acceptors enabled precise quantification of electrons transferred externally per mole of NH_4_^+^ oxidised, providing a more accurate assessment of extracellular electron transfer (EET) activity than metal oxide-based systems, where electron transfer for nutrient acquisition cannot be distinguished from respiratory EET (Patil et al., 2012). This interpretation is further supported by the current profiles recorded throughout the experimental period (Figure S1, Supplementary Material), which show a progressive increase in average current across all applied potentials, with the +800 mV reactor consistently generating the highest current output; the gradual rise in current over the 14-day period suggests concurrent development of an electroactive biofilm on the anode surface. Collectively, these results indicate that greater electron availability at the electrode surface facilitates microbial electron transfer and stimulates biofilm activity, consistent with previous reports by Kadam et al., (2023) and Vilajeliu-Pons et al., (2018). The intermediate performance observed at +600 mV further reinforces this dose-dependent trend, while the comparatively lower removal at +400 mV suggests that electron availability became a limiting factor under reduced potential.

Because the BES experiments were conducted under strict anaerobic conditions, the growth of comammox organisms, ammonia-oxidising bacteria (AOB), and ammonia-oxidising archaea (AOA) was effectively inhibited. No accumulation of NO_2_^-^ or NO_3_^-^ was detected in the effluent, indicating that nitrite/nitrate did not accumulate as a residual electron acceptor pool. Although gaseous N_2_ was not directly quantified in this study (e.g., via gas chromatography or isotope-pairing techniques), the absence of NO_2_^-^/NO_3_^-^ accumulation together with the stoichiometric ammonium-to-nitrogen removal pattern observed (Section 3.1) is consistent with N_2_ as the expected end product of ANAMMOX metabolism, in agreement with previous reports (Khanthong et al., 2023; Shaw et al., 2020). Additionally, the enhanced performance observed at elevated potentials likely results from increased electron availability at the electrode surface, which facilitates microbial electron transfer and stimulates biofilm activity (Priks et al., 2024; Shaw et al., 2020). The intermediate results at +600 mV further support this dose-dependent relationship between applied electric potential and ANAMMOX metabolic activity.

### Synergistic interaction between ANAMMOX and acetogen in the BES_CAN reactor

Based on the optimal performance observed at +800 mV in BES_ANA (Section 3.2), this potential was selected as the condition for ANAMMOX-driven operation in the integrated BES_CAN reactor. The synergistic interaction between ANAMMOX and acetogenic bacteria was first evaluated under open-circuit conditions (0 mV), confirming baseline activity in the absence of external electrical stimulation (Figure S2 in the Supplementary Material). Subsequently, the BES_CAN system was operated under two electrochemical configurations: an ANAMMOX-driven configuration with the anode as the working electrode (+800 mV vs. Ag/AgCl), and an acetogen-driven configuration with the cathode as the working electrode (-800 mV vs. Ag/AgCl).

In the ANAMMOX-driven configuration (+800 mV), the ammonium removal rate reached 51.35 ± 1.15 mg·L^-1^·d^-1^, with a removal efficiency of 95.62% and a coulombic efficiency of 62% by the end of the experiment (Figures 3a and 3b). In contrast, the acetogen-driven configuration (-800 mV) yielded a significantly lower ammonium removal rate of 22.75 ± 1.03 mg·L^-1^·d^-1^ and a removal efficiency of 39.72%, despite achieving a slightly higher coulombic efficiency of 68% (Figures 3a and 3b). These differences were statistically significant (p < 0.05) (Tables S8 – S10 in the Supplementary Material), reflecting the distinct electrochemical roles assigned to each microbial community under the two configurations. Both configurations were employed to compare system performance, evaluate the directionality of electron transfer, and assess the synergistic interactions between the ANAMMOX and acetogenic consortia within the BES_CAN reactor.

**Figure 3.**
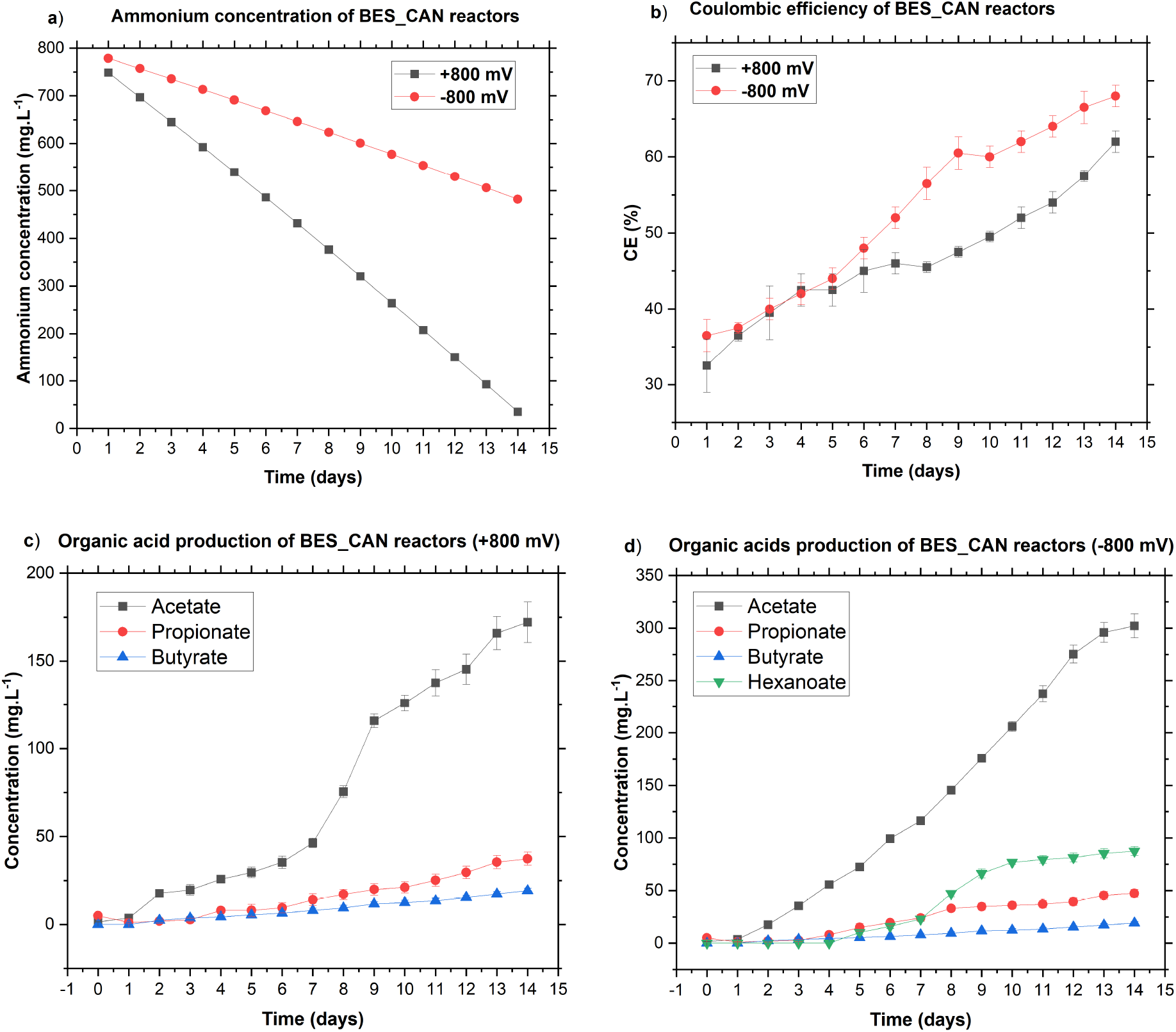
Electrochemical and metabolic performance of BES_CAN reactors under +800 mV and −800 mV vs Ag/AgCl applied potentials. (a) Ammonium concentration over time in BES_CAN reactors operated under the ANAMMOX-driven (+800 mV) and acetogen-driven (−800 mV) configurations. (b) Coulombic efficiency of BES_CAN reactors under the same two configurations over the 14-day operational period. (c) Organic acid production profile at the cathode chamber of BES_CAN reactor under the ANAMMOX-driven configuration (+800 mV). (d) Organic acid production profile at the cathode chamber of BES_CAN reactor under the acetogen-driven configuration (−800 mV). Acetate accumulated more slowly in (c) than in (d), exceeding 150 mg L⁻¹ by day 14, while propionate and butyrate remained substantially lower. Acetate concentration exceeds 300 mg L⁻¹ by day 14 in (d), while propionate, butyrate, and hexanoate increased more moderately.

On the cathode side, organic acid production was detected under both configurations (Figures 3c and 3d), though the acetogen-driven configuration (-800 mV) yielded substantially higher concentrations of organic acids (Figure 3d). Under this configuration, acetate accumulated most rapidly, exceeding 300 mg·L^-1^ by day 14, while propionate, butyrate, and hexanoate exhibited moderate but consistent increases throughout the experiment (Figure 3d). Under the ANAMMOX-driven configuration (+800 mV), acetate also dominated the organic acid production profile, exceeding 150 mg·L^-1^ by the end of the experiment, while propionate and butyrate accumulated at substantially lower concentrations (Figure 3c). Despite the substantial accumulation of organic acids at the cathode (particularly acetate), pH remained within a near-neutral range (pH 6.8–6.9) throughout the experiment in both configurations (Tables S2-S3, Supplementary Material), indicating that the buffering capacity of the medium was sufficient to prevent acidification that could otherwise inhibit acetogenic activity. These results confirm that acetogens were actively reducing CO_2_ to organic compounds via the acetogenesis pathway, and that cathodic potential is a key determinant of organic acid yield and product distribution. Beyond organic acid accumulation, the rate of CO_2_ reduction itself was also evaluated to assess the electron-to-carbon conversion efficiency. The CO_2_ reduction rate exhibited dynamic behaviour across both configurations (Figure S2 in the Supplementary Material). In the acetogen-driven configuration (-800 mV), the CO_2_ reduction rate was initially lower than the ammonium removal rate from days 1 to 8, reaching 12.4 ± 2.1 mg·L^-1^·d^-1^. However, from days 9 to 11, the CO_2_ reduction rate surpassed the ammonium removal rate, peaking at 31.7 ± 3.4 mg·L^-1^·d^-1^, before declining again from day 12 onwards. This pattern suggests that acetogenic bacteria require an acclimation period before achieving efficient autotrophic CO_2_ reduction at the cathode.

The observed variability in CO_2_ reduction rate may be attributed to competing side reactions such as hydrogen evolution, which consume electrons that would otherwise be available for CO_2_ reduction, as well as mass transfer limitations from the gas phase to the liquid phase, resulting in inconsistent CO_2_ availability at the electrode surface. Additionally, dynamic changes in the boundary layer thickness, bubble formation, and local pH shifts near the electrode surface may further modulate the electrochemical and microbial reaction environment (Priks et al., 2024; Badgujar et al., 2020). In the ANAMMOX-driven configuration (+800 mV), the cathode served as the counter electrode, and the CO_2_ reduction rate fluctuated more markedly, averaging 8.3 ± 3.2 mg·L^-1^·d^-1^ over the experimental period. The lower and less stable CO_2_ reduction under this configuration is consistent with the reduced electron availability at the counter electrode, where no fixed cathodic potential was applied to drive the acetogenic metabolism. These findings highlight the critical importance of cathodic potential control in determining the balance between nitrogen removal and carbon fixation in the coupled BES_CAN system.

### Microbial community, morphology, and SEM analysis

Because microbial community composition was not directly characterised via 16S rRNA gene sequencing or metagenomics in this study, the following community descriptions are inferred from inoculum origin and prior characterisation of similar enrichment cultures (Wang et al., 2025) for the ANAMMOX and hence, should be interpreted as putative rather than confirmed. Since the inoculum used in this study was sourced from the same origin as that described by Wang et al., (2025), *Candidatus Brocadia* was likely the dominant ANAMMOX bacterium in the enriched sludge, with other genera, including *Candidatus Kuenenia*, *Candidatus Scalindua*, and *Candidatus Anammoximicrobium* also potentially present. *C. Brocadia*’s ability to form structured biofilms and engage in extracellular electron transfer has been documented in previous studies (Shaw et al., 2020), supporting its potential role as the primary electroactive species in the BES_ANA and BES_CAN reactors employed in this study. Future studies should incorporate 16S rRNA gene amplicon sequencing or metagenomics to confirm taxonomic identity, track community shifts under varying electrochemical conditions, and elucidate the functional roles of individual community members in electron transfer and nitrogen removal processes.

The acetogen communities used in this study was identical to that used in the previous study (Abbas and Islam, 2026). The acetogenic community was dominated by *Clostridium sensu* stricto 10 and *Sporomusa ovata*, with *Clostridium sensu* stricto 12 and other *Clostridium* species also detected, based on characterisation from our previous study. *Sporomusa ovata* is a well-established model acetogen known for its capacity for direct electron uptake from cathode surfaces and efficient CO_2_ reduction to acetate via the Wood-Ljungdahl pathway (Priks et al., 2024; Badgujar et al., 2020). Its presence in the cathodic biofilm is consistent with the high acetate concentrations observed in the BES_CAN reactors, particularly under the acetogen-driven configuration (-800 mV). *Clostridium* species, meanwhile, are known to produce a broader spectrum of VFAs including propionate, butyrate, and hexanoate through chain elongation reactions, which aligns with the diverse organic acid profiles detected in this study (Badgujar et al., 2020). The co-existence of these acetogenic species likely contributed to the product diversity observed at the cathode, with *Sporomusa ovata* driving primary acetate production and *Clostridium* species facilitating secondary chain elongation to produce longer-chain organic acids.

In contrast to the community composition discussed above, biofilm morphology was directly assessed via SEM, providing empirical structural evidence of applied-potential effects on the biofilm development. SEM analysis revealed (Figure 4) progressive changes in biofilm morphology corresponding to enrichment conditions and applied potentials. ANAMMOX cells from the parent stock exhibited a heterogeneous surface morphology with locally aggregated particulate structures dispersed across a relatively smooth underlying matrix (Figure 4a). This loose, unstructured morphology is characteristic of the early-stage biofilm development, where cell-to-cell interactions and extracellular polymeric substances (EPS) production are not yet fully established. Following Fe^2+^ enrichment, the biofilm became noticeably denser, more compact, and structurally more complex (Figure 4b), consistent with enhanced metabolic activity and accelerated biomass accumulation. The enriched iron ions likely facilitated the formation of EPS, which are critical for biofilm cohesion and stability, and may have enhanced microbial electron transfer by serving as redox-active cofactors within the biofilm matrix (Priks et al., 2024). This observation is consistent with previous reports demonstrating that Fe^2+^ supplementation promotes EPS production and strengthens biofilm integrity in ANAMMOX cultures (Liu et al., 2024; Liu and Ni, 2015).

**Figure 4.**
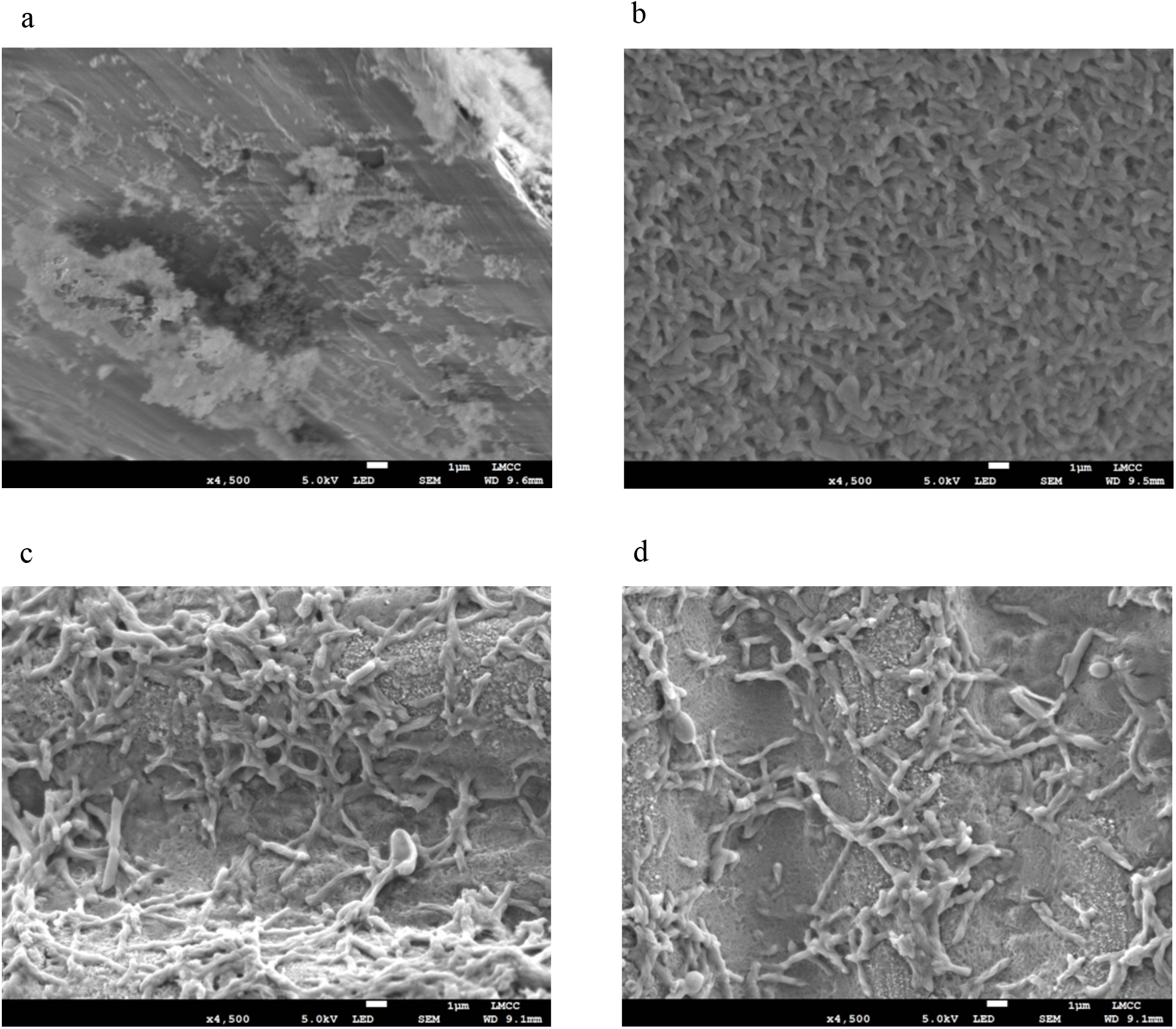
Scanning electron microscopy (SEM) micrographs (4,500× magnification, 5.0 kV accelerating voltage) showing ANAMMOX biofilm morphology at different growth conditions and electrode locations. (a) Parent stock ANAMMOX biomass prior to enrichment, showing a heterogeneous surface with loosely aggregated particulate structures dispersed across a relatively smooth underlying matrix, characteristic of the early-stage biofilm development. (b) ANAMMOX biomass formation under Fe²⁺ supplemented growth medium, showing a denser, more compact, and structurally complex biofilm with an interconnected porous network, consistent with enhanced EPS production and metabolic activity. (c) Biofilm on the anode surface of BES_CAN reactor under the ANAMMOX-driven configuration (+800 mV), showing a dense, well-organised, three-dimensional structure with interconnected tubular and branched features indicative of a mature, electroactive biofilm. (d) Biofilm on the counter electrode surface of BES_CAN reactor under the ANAMMOX-driven configuration (+800 mV), showing a comparatively thinner and less organised structure, consistent with its passive electrochemical role in the absence of an applied working potential.

When the BES_CAN was operated under the ANAMMOX-driven configuration (+800 mV), and the anode was used as the working electrode, the ANAMMOX cells formed a dense, well-organised, three-dimensional biofilm on the anode surface (Figure 4c), characterised by interconnected tubular and branched features indicative of a mature, electroactive biofilm architecture. The increased biofilm compactness and thickness under applied potentials reflect a well-documented response of electroactive microorganisms to anodic polarisation, whereby the electrode acts as a continuous electron sink, sustaining high metabolic flux and promoting biofilm stratification (Khanthong et al., 2023; Rodríguez Arredondo et al., 2015). The structured, porous nature of the biofilm likely facilitated the efficient substrate diffusion and electron transfer within the biofilm matrix, further supporting the high ammonium removal rates observed at +800 mV. In contrast, the biofilm on the counter electrode surface was less dense and less organised (Figure 4d), reflecting its passive electrochemical role. The absence of a fixed applied potential at the counter electrode limits the electrochemical driving force for microbial attachment and metabolic activity, resulting in a thinner, less structured biofilm compared to the working electrode (Khanthong et al., 2023).

Collectively, the SEM observations provide morphological evidence supporting the electrochemical performance data, demonstrating that applied potential not only enhances nitrogen removal rates but also drives structural reorganisation of the ANAMMOX biofilm toward forming a more compact and electrochemically active architecture. These findings underscore the importance of electrode surface interactions in governing biofilm development and metabolic performance in BES-based wastewater treatment systems.

While this study provides a proof-of-concept platform at laboratory scale, future work should prioritise three directions. First, 16S rRNA amplicon sequencing or metagenomics should be used to directly verify the ANAMMOX and acetogenic community composition inferred in this study. Second, electrode materials and reactor configuration should be optimised to reduce competing side reactions such as hydrogen evolution, thereby improving electron-to-carbon conversion efficiency at the cathode. Third, the BES_CAN system should be scaled up and evaluated using real, ammonium-rich wastewater streams, such as anaerobic digestate, livestock wastewater, or aquaculture effluent, at a pilot scale of several litres to tens of litres working volume, over extended operational periods (e.g., several months), to assess the long-term biofilm stability, treatment robustness under fluctuating influent composition, and the economic feasibility of coupling nitrogen removal with organic acid recovery.

## Conclusion

This study successfully demonstrated the feasibility of an integrated bioelectrochemical system, BES_CAN, coupling ANAMMOX at the anode with acetogenic CO_2_ fixation at the cathode for simultaneous nitrogen removal and carbon valorisation. Fe²⁺ supplementation in the growth medium enhanced ANAMMOX enrichment, while applied electrode potentials stimulated extracellular electron transfer, biofilm development, and ammonium oxidation. The coupled BES_CAN reactor achieved high nitrogen removal under the ANAMMOX-driven configuration and enhanced organic acid production under the acetogen-driven configuration, highlighting the ability to direct electron flux towards either wastewater treatment or resource recovery objectives. SEM observations further confirmed that electrochemical stimulation promoted the formation of dense, electroactive biofilms associated with improved system performance. To the best of our knowledge, this study is among the first to demonstrate the direct bioelectrochemical coupling of ANAMMOX-driven nitrogen removal and acetogenic CO₂ fixation within a single integrated reactor for simultaneous nutrient remediation and carbon valorisation. Overall, this work establishes a proof-of-concept platform for coupling nitrogen and carbon bioremediation within a single reactor and provides a foundation for the development of next-generation bioelectrochemical technologies for sustainable wastewater treatment, carbon utilisation, and circular resource recovery.

## Author Contributions

A. Abbas (Conceptualisation, experiments/investigation, and writing–original draft, writing-review and editing), and M. Ahsanul Islam (Conceptualisation, supervision, funding acquisition, writing–review and editing).

## Data Availability

The raw data supporting the conclusions of this article will be made available by the authors without undue reservation.

